# Pooled measurement of genetic variant effects on chromatin accessibility through deaminase recording with varACCESS

**DOI:** 10.64898/2026.12.07.772032

**Authors:** Justin Delano, Jane Rosin, Ellie Gibbs, Jordan Jalbert-Ross, Tian Yu, Jing Zhao, Guillaume Lettre, Luca Pinello, Richard I. Sherwood

## Abstract

Noncoding variants associated with human phenotypes often act by altering chromatin accessibility. We present varACCESS, a high-throughput genome-integrated assay that records chromatin accessibility as cytosine deamination within a library of designed sequences. In HepG2 cells, varACCESS screened 7,499 sequences covering 3,413 variant pairs at 2,041 independent loci. varACCESS tracked endogenous accessibility mapped by ATAC-seq, matched the reported direction at 86% of liver chromatin accessibility quantitative trait loci, and agreed with published saturation mutagenesis for *LDLR* promoter variants (ρ = 0.84).

## Main text

Genome-wide association studies (GWAS) have linked thousands of loci to human traits and disease risk. The majority of associated variants lie in non-coding sequence, and many act by altering the activity of cis-regulatory elements, thus impacting the expression of effector genes. Variant effects on gene regulation can be inferred in populations through quantitative trait locus mapping, which associates genotype with gene expression (eQTL) or chromatin accessibility (caQTL) across genotyped cohorts^1,2^. Accessibility QTLs recover regulatory signal that expression QTLs miss: in liver they yield threefold more GWAS colocalizations than liver eQTLs^3^, and in immune cells they explain about 50% more GWAS loci^4^ and account for disease associations that eQTLs in the same cells do not^5^. However, QTL mapping is associative: it is confounded by linkage disequilibrium among co-inherited variants, and it reaches only variation that segregates at appreciable frequency in the cohort. Massively parallel reporter assays (MPRAs) provide a complementary, experimentally controlled approach. Because sequences can be designed as oligonucleotide libraries, MPRAs compare reference and alternate alleles directly, separate linked variants, and test any sequence regardless of its population frequency^6–8^. MPRAs read transcriptional output, whereas many regulatory variants act by altering chromatin state even where steady-state transcription is unchanged^9^. Chromatin accessibility marks the regulatory elements active in a given cell state^10^, and accessible regions contain a large share of the regulatory variation that mediates disease risk^9^.

The most widely used accessibility assays, DNase-seq^11^ and ATAC-seq^12^, report accessibility by cleaving exposed DNA, which destroys the template and is incompatible with the PCR amplification of a defined, barcoded pool. Dam methylation has been used to measure differential accessibility on integrated libraries of thousands of designed sequences^13^, but that readout is digital per molecule, and so is insensitive to the weak changes expected of most accessibility-altering variants. A separate class of assays introduces a covalent base modification onto exposed DNA, circumventing strand termination and allowing near-nucleotide-resolution measurement at endogenous loci, including a pooled series of variants at a single locus^14–17^. Among these, double-stranded-DNA cytosine deaminases such as DddA^18^ are particularly well suited to high-throughput screening. Deamination converts an exposed cytosine to uracil, which is read as thymine by uracil-tolerant polymerases, making the accessibility signal compatible with PCR-based library preparation.

Here we develop variant-resolved Accessible Chromatin by Cytosine Editing Site Sequencing (varACCESS), in which a library of defined sequence variants is lentivirally integrated into the genome and accessibility is probed in intact nuclei with DddA^16^, converting the accessibility of thousands of alleles into a per-base editing fraction (**Fig. 1a**). Because paired alleles are assayed in the same cell population, varACCESS measures differential accessibility while controlling for cellular environment and batch.

**Fig. 1.**
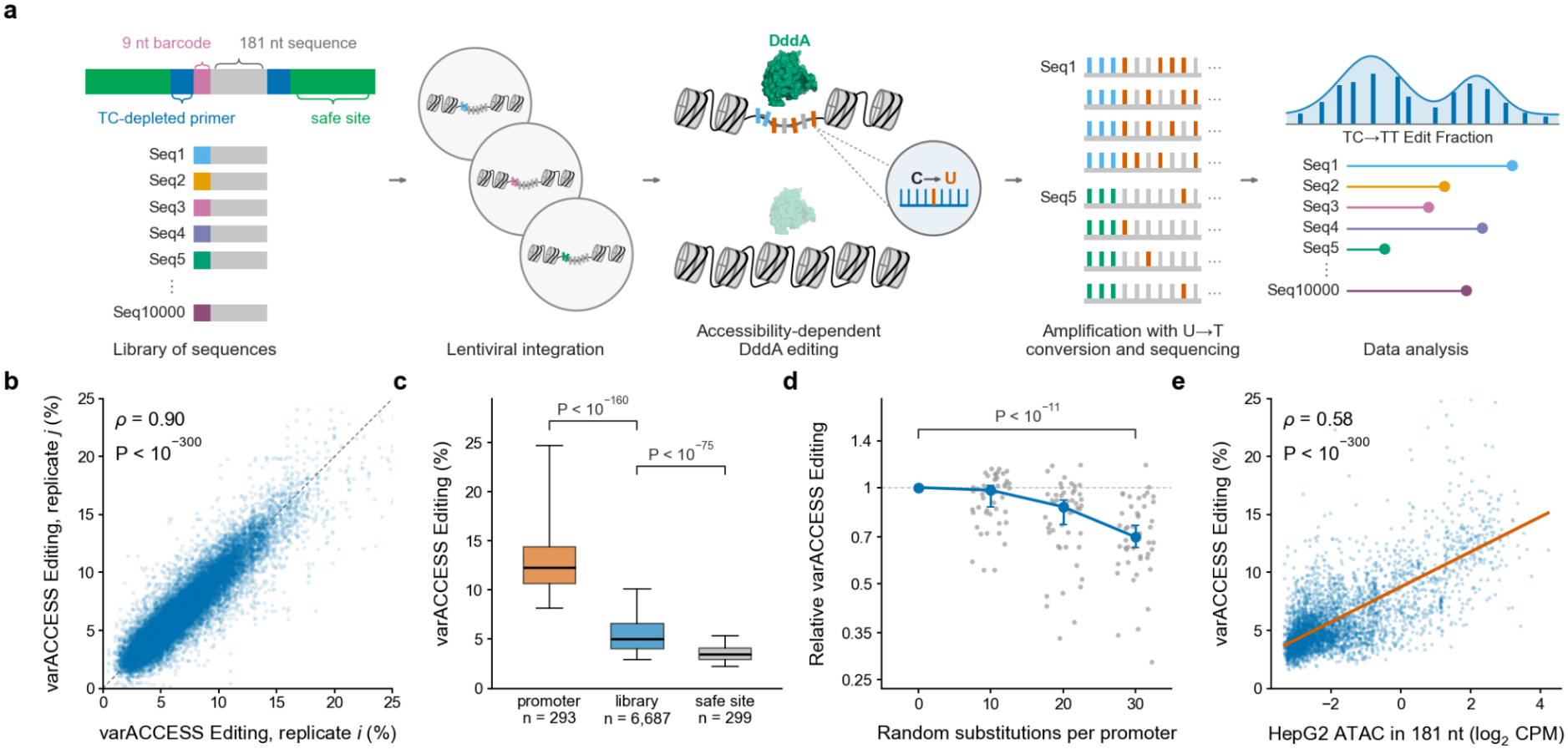
varACCESS measures chromatin accessibility of designed sequences. **a**, Assay schematic. **b**, Editing score of each sequence in one replicate against another, over all six replicate pairs; n = 7,362 sequences measured in all four replicates, median pairwise Spearman ρ = 0.912, range 0.903–0.922. **c**, Editing score by library class; n = 293 housekeeping promoters, 6,687 screened library sequences and 299 genomic safe sites, medians 12.3%, 5.0% and 3.5%, promoters separating from safe sites at AUROC = 0.999; brackets, two-sided Mann–Whitney U tests. **d**, Each promoter mutant divided by its own wild type after 10, 20 and 30 cumulative substitutions; n = 48 complete series, medians 0.98, 0.87 and 0.70, P = 9.73 × 10−13 for the comparison from wild type to 30 substitutions, two-sided paired Wilcoxon signed-rank test. **e**, Editing score against HepG2 ATAC-seq in the same 181-nt genomic window; n = 3,770 genotype-matched windows, Spearman ρ = 0.581, 95% CI 0.556–0.605; line, least-squares fit. Boxes, median and interquartile range; whiskers, 5th and 95th percentiles.

We designed a library of 7,499 181-nt sequences, each paired with a unique 9-nt barcode and flanked by PCR handles free of editable TC and GA dinucleotides. We included 300 housekeeping promoters^19^ as positive controls, 300 genomic safe-site sequences^20^ as negative controls, and a dosage series adding 10, 20 or 30 substitutions to 50 housekeeping promoters. To evaluate concordance with caQTL data, we included 1,050 liver caQTL variants and 1,050 non-caQTL variants matched on peak width and distance to peak center^3^, each as reference and alternate alleles. We added 260 *LDLR* promoter variants predicted by AlphaGenome^21^ to lower (n = 100), raise (n = 100) or not change (n = 60) liver *LDLR* expression, and 2,104 oligonucleotides covering 1,053 variants at 18 lipid-trait GWAS loci (**Supplementary Table 1**).

We screened the library in HepG2 cells carrying a TASOR knockout, which prevents silencing of the integrated construct, in four biological replicates (**Supplementary Table 2**). We scored each sequence by the fraction of reads edited at each of its editable nucleotides on both strands, averaged across the sequence (**Methods**); across the library this editing fraction had a median of 5.1%. Scores were reproducible across replicates (median pairwise Spearman ρ = 0.912; n = 7,362 inserts) (**Fig. 1b**). All 6,323 sequences measured in both the treated cells and the plasmid libraries scored above their plasmid background (**Extended Data Fig. 1**). Housekeeping promoters scored well above genomic safe sites (AUROC = 0.999) (**Fig. 1c**). Editing decreased with mutational load, to a median of 98%, 87% and 70% of the wild type, falling in 46 of 48 series after 30 substitutions (P = 9.73 × 10^−13^, two-sided paired Wilcoxon signed-rank test) (**Fig. 1d**). To demonstrate varACCESS in a different cellular system, we extended this series to 180 substitutions and screened it in TeloHAEC aortic endothelial cells (**Extended Data Fig. 2** and **Supplementary Table 3**). Editing fell to 98%, 85% and 73% of the wild type at 10, 20 and 30 substitutions, and to 44% at 180, where a fully substituted promoter scored at the level of the safe-site controls. Promoters and safe sites separated as they did in HepG2 (AUROC = 0.970), and scores for the 575 inserts assayed in both cell types agreed between them (Spearman ρ = 0.836). This was expected for the housekeeping promoters and safe sites, which are not cell-type-specific.

We next asked whether the accessibility of an integrated sequence reflects accessibility at its endogenous locus, as measured by a complementary assay, ATAC-seq in HepG2. varACCESS scores correlated with HepG2 ATAC-seq signal in the corresponding 181-nt genomic windows (Spearman ρ = 0.581, 95% CI 0.556–0.605; n = 3,770 windows) (**Fig. 1e** and **Supplementary Table 4**). Because the library carries both alleles, we could score each window with the allele HepG2 itself carries (**Methods**). ATAC-seq replicates agree with one another at ρ = 0.951 over these windows, placing a ceiling on attainable agreement. Single varACCESS replicates were nearly as reproducible (ρ = 0.932) from 32-fold less sequencing, , and agreement reached 95% of its full-depth value at 29 reads per insert and 99% at 117 (**Extended Data Fig. 3**).

In contrast to caQTL mapping, which measures accessibility across donors, varACCESS compares alleles in one HepG2 population (**Fig. 2a,b**). caQTL alleles tend to differ in editing across the element (**Fig. 2c**). Across the benchmark panels, caQTL variants showed larger differential editing than non-caQTL variants (median absolute difference 0.0106 vs. 0.0027; U = 857,714; n = 1,040 and 1,043; P = 8.0 × 10^−117^, two-sided Mann–Whitney U test; AUROC = 0.79) (**Fig. 2d**). At a 5% false discovery rate we detected an effect at 467 of 1,036 tested caQTL variants (45.1%), 157 of 1,042 non-caQTL variants (15.1%), and 1 of 6,198 null comparisons built from replicate splits of the same construct (**Methods**). Measured effects agreed in direction with the reported liver effects at 891 of 1,040 caQTL variants (85.7%) and at 449 of the 467 significant variants (96.1%) (**Fig. 2e**). Direction agreed at 77.1% even among the 573 variants that did not reach significance (P = 2.2 × 10^−40^, two-sided binomial test), indicating that the detection threshold rather than the measurement limits the call rate. The panel was selected for variants with strong published effects, so these rates describe recovery of established caQTLs, and we compare direction rather than magnitude (**Supplementary Note 1**). The matched panel is not a set of established nulls: nearly all of its variants lie within a liver accessibility peak and were undetected across 138 donors rather than shown to be inert. The 15.1% is an upper bound on the false-positive rate rather than an estimate of it. Against allelic ratios from an earlier 20-donor liver study^2^, the measured effects agreed at Spearman 0.73 with 84.8% sign agreement over 770 variants.

**Fig. 2.**
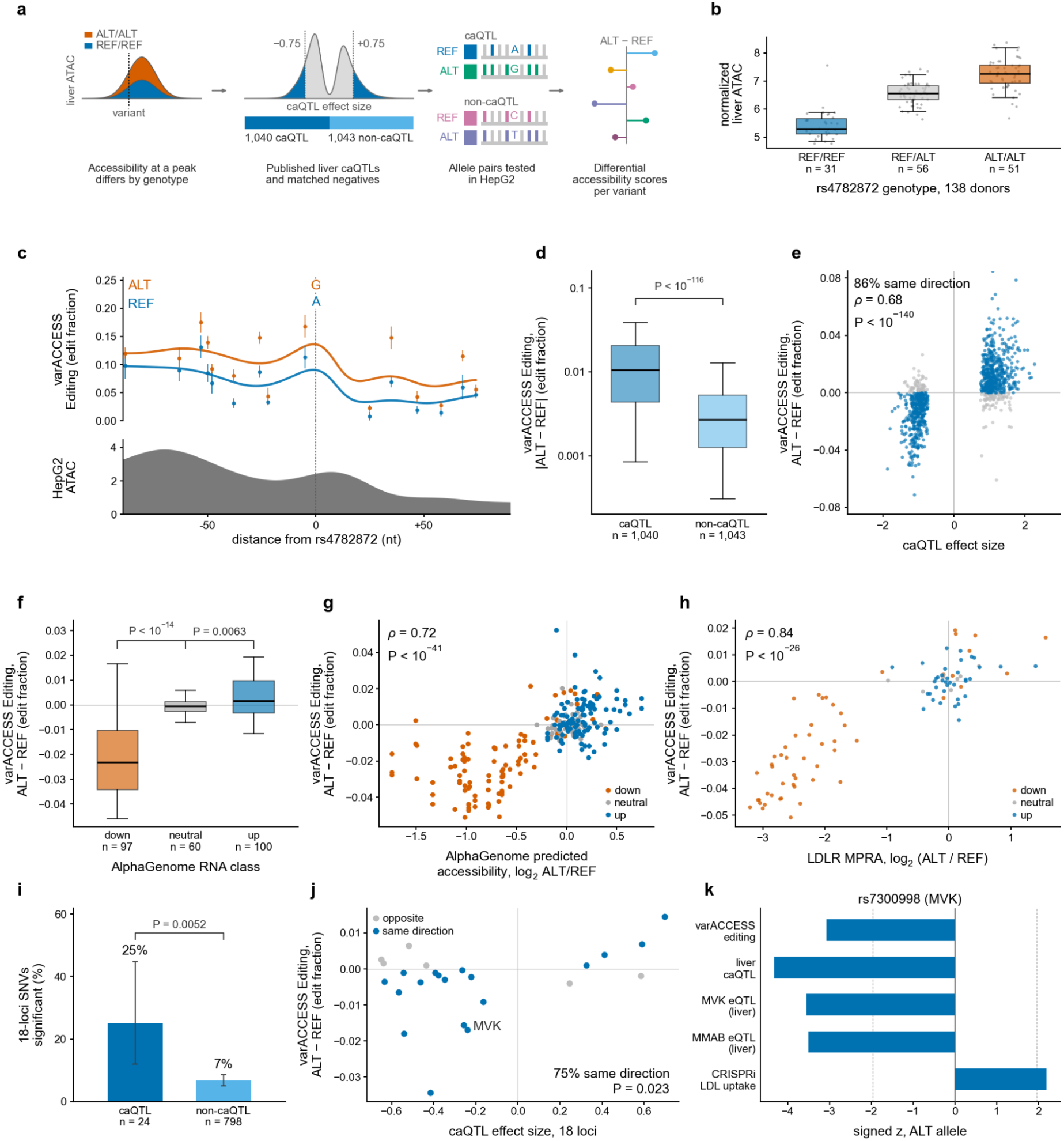
varACCESS recovers allelic effects at liver caQTLs, in the LDLR promoter and at lipid-trait GWAS loci. **a**, The screen, from a published liver caQTL to the differential editing score of each allele pair. **b**, Normalized liver accessibility at rs4782872 by genotype; n = 138 donors. **c**, Per-position editing of both alleles of the same variant, with HepG2 ATAC-seq beneath. **d**, Absolute allelic difference in editing fraction; n = 1,040 caQTL and 1,043 non-caQTL variants, AUROC 0.79, two-sided Mann–Whitney U test. **e**, Measured effect against published caQTL effect size, same variants; no line is fitted across the selection gap. **f**, Effect by AlphaGenome design class; n = 257 variants, 68 of 97, 2 of 60 and 18 of 100 called, two-sided Mann–Whitney U tests. **g**, The same effects against the continuous AlphaGenome score; interval, cluster bootstrap over wild-type inserts, 2,000 draws. **h**, varACCESS effects against saturation-mutagenesis coefficients; n = 98 variants, against 0.95 between that assay’s own two libraries. Color as in f. **i**, Variants called at the 18 lipid-trait GWAS loci by published caQTL status, 6 of 24 against 53 of 798, two-sided Fisher exact test, Wilson 95% intervals. **j**, The same comparison as e at those 24 variants, two-sided binomial test. **k**, Every measurement at rs7300998 on one signed axis, oriented to the alternate allele. Boxes show quartiles with whiskers at the 5th and 95th percentiles.

Endogenous HepG2 ATAC-seq can assess allelic differences only at heterozygous sites (**Extended Data Fig. 4**). At the 244 such caQTL loci, varACCESS tracked the reported liver effect more closely than allelic imbalance in HepG2 ATAC-seq (Spearman ρ = 0.74 vs. 0.58; difference +0.154, 95% CI +0.071 to +0.242). A transcription-factor motif changed at 312 of the detected caQTL variants and 62 of the detected non-caQTL variants. A strengthened motif accompanied increased editing, matching the direction of the measured effect at 85.6% and 74.2% of these (**Supplementary Table 5**).

We next assessed the *LDLR* promoter variants. varACCESS detected an effect at 88 of the 257 tested variants, 65 lowering and 23 raising accessibility. Detection and direction both followed the design: 68 of 97 tested down-class variants were called, against 18 of 100 up-class and 2 of 60 neutral, and 76 of the 86 calls in the two directional classes moved as predicted (88.4%, P = 1.05 × 10^−13^, two-sided binomial test) (**Fig. 2f** and **Extended Data Fig. 5**). The neutral class is the only one not selected on predicted magnitude, and its 3.3% call rate falls below the 15.1% of the matched non-caQTL panel. Within the down class, the calls concentrated in the Sp1-binding repeats 1 and 3: 34 of 35 variants there were called, against 34 of 62 elsewhere in the promoter (P = 4.85 × 10^−6^, two-sided Fisher exact test) (**Extended Data Fig. 5**). Across all 257 the measured effect tracked the AlphaGenome prediction at Spearman ρ = 0.72 (95% CI 0.61–0.79), though variants were nominated on predicted effect (**Fig. 2g**, **Extended Data Fig. 6,** and **Supplementary Table 6**).

A published saturation mutagenesis of the *LDLR* promoter measures 98 of the varACCESS-tested variants independently^8^. Across these variants, effects agreed at ρ = 0.84 (95% CI 0.72–0.90), against 0.95 between that assay’s own two libraries, and 41 of the 42 variants significant in both agreed in direction (**Fig. 2h**).

The library also carried 1,053 variants at 18 lipid-trait GWAS loci, chosen because the same variants were profiled by MPRA, base editing and CRISPRi (manuscript in preparation). varACCESS called 76 of 957 single-nucleotide variants and 8 of 61 indels, both below the 15.1% called in the non-caQTL panel. That panel was matched into accessible chromatin, with 99.8% of its variants inside a liver accessibility peak, against 17.6% of these GWAS-locus variants. Twenty-four of the tested variants are liver caQTLs in the published study^3^. These were called nearly four times as often as the 798 variants tested at the same loci but not reported as caQTLs, 25.0% against 6.6% (P = 0.0052, two-sided Fisher exact test) (**Fig. 2i**, **Extended Data Fig. 7,** and **Supplementary Table 7**). Their measured effects agreed in direction with the published effect at 18 of 24 (P = 0.023, two-sided binomial test) (**Fig. 2j**), although the published effects at these loci are half the size of those in the designed panel (median |β| 0.43 against 1.05), and the called variants at these loci tracked AlphaGenome’s predicted accessibility change at Spearman 0.63 (**Extended Data Fig. 7**).

We examined two variants linked with lipid traits and associated genes. The alternate allele of rs7300998 lowered editing in all four replicates (q = 0.041). The same allele lowers accessibility at the liver chromatin accessibility peaks it tags and lowers *MVK* and *MMAB* expression in GTEx liver, and inhibiting the element in the companion CRISPRi screen raises LDL uptake. Of the two, *MVK* is in the cholesterol biosynthesis pathway, and its knockout increases LDL-C uptake^22^, so the alternate allele rs7300998 may reduce the activity of an *MVK* regulatory element, thereby decreasing *MVK* expression and increasing LDL-C uptake (**Fig. 2k**). The alternate allele of rs194749 halved accessibility across the sequence, weakened an NFI-family binding site, and matched the sign of both the published liver caQTL and the result of installing this allele in a base editing LDL-uptake screen (**Extended Data Fig. 8**). The variant rs194749 lies in a GWAS linkage group associated with HDL-C levels and sits near known lipid regulator *ZFP36L1*, whose knockout alters HDL in mice^23^ and which also controls *LDLR* mRNA stability^24^. The lack of eQTL evidence at this locus obscures mechanistic interpretation of how the variant affects lipid levels.

Together, these results demonstrate that varACCESS records chromatin accessibility as deamination within the designed sequence itself, so one amplicon read carries both an allele’s identity and its accessibility. Both alleles of a variant can therefore be compared in a single cell population, whatever the genotype of the host cells, and the assay reaches variation that population mapping cannot: rare alleles, variants locked in linkage with their neighbors, and sequences that no cohort carries. Agreement with endogenous accessibility was already within 5% of its full-depth value at 29 reads per sequence. At that depth a library of 75,000 sequences could be scored in four replicates with about 12 million assigned reads, roughly half the sequencing used here.

Several features of the assay constrain the interpretation of these measurements. Each element is scored as a 181-nt fragment, removing contributions from the surrounding chromatin context and replacing them with those provided by inert safe-site flanks and the lentiviral integration site, which may alter activity, as in a transcriptional reporter assay. Only TC and GA positions are readable, which leaves some elements sparsely covered; deaminases with other sequence preferences would reach the rest.

In sum, we anticipate that varACCESS will be broadly applicable to measuring regulatory variation across cell types, perturbations, and variant classes that population mapping misses. Allele-resolved accessibility should help interpret noncoding variation at GWAS loci and in clinical sequencing, select regulatory targets for base and prime editing, and supply measured ground truth for the sequence models now used to predict variant effects on chromatin. Moreover, because varACCESS assays designed sequences, it can generate large training sets, including variants not observed in human populations, to improve the next generation of these models.

## Methods

### Cell lines and cell culture

The target line was HepG2 TASOR-KO, in which knockout of TASOR prevents silencing of the integrated construct. HEK293FT cells were used for lentivirus packaging. Both lines were maintained in DMEM supplemented with 10% FBS at 37 °C in 5% CO2.

### Library design and synthesis

Each library member was synthesized as 5′-TGGTAAAACGGCATAGGGGT-N₁₉₀-TGGTGGCTGGTAAGGTACAA-3′, 230 nt in total, where N₁₉₀ is a 9-nt barcode followed by a 181-nt insert carrying the variant with 90 nt of genomic context on each side. The two constant 20-nt arms contain no TC or GA dinucleotide and therefore carry no editable position, so all measured editing falls within the designed insert; they serve both as PCR handles and as homology arms for assembly into the entry vector.

The library comprised 7,499 unique oligonucleotides: 2,100 caQTL and 2,100 non-caQTL inserts, 1,050 variants in each panel as a reference and an alternate insert, matched on peak width and distance to peak center; 300 housekeeping-promoter positive controls; 300 genomic safe-site negative controls; 150 mutation-series inserts, 50 promoters each carrying 10, 20 and 30 cumulative substitutions; 445 *LDLR* promoter inserts, 260 variants on 185 wild-type inserts; and 2,104 inserts at 18 lipid-trait GWAS loci, 1,053 variants. **Supplementary Table 1** lists every oligonucleotide with its insert, barcode, design annotation and genomic window.

### Variant selection and panel matching

Variants were drawn from the published liver caQTL study of 138 donors^3^. The caQTL panel is 1,050 lead caQTL variants, one per peak and in every case the lead rather than a linked proxy, at an absolute published effect of at least 0.745 inverse-normal between-donor standard deviations per alternate allele (median 1.05, maximum 2.275; −log_10_ P from 8.3 to 43.8). Of the 10,084 published variants above that threshold, the 1,050 were taken by a composite rank over effect size, significance, the number of editable sites shared by both alleles, and peak support, excluding candidates whose two alleles differed substantially in editable-site count. Because the panel was selected on already-significant published effects, agreement with those effects is a rediscovery rather than a discovery.

The non-caQTL panel is 1,050 variants from the published background set in peaks with no detected caQTL, over 972 peaks, 904 of them contributing one variant. It was matched to the caQTL panel on peak width and distance to peak center, medians of 284.5 against 284 nt and 25.5 against 24.5 nt (two-sided Mann–Whitney U test, P = 0.62 and P = 0.65). The two published sets are disjoint by construction.

The panels differ in baseline liver accessibility, GC content and editable-site count, and are not accessibility-matched. Wild types for the mutation series sat among the promoter controls^19^ and safe sites^20^, identified by insert sequence.

### Library cloning

The varACCESS lentiviral entry vector, pLenti Safe3 entry NeoR, places the barcoded insert between the two handles, which are in turn flanked by approximately 500 nt of human genomic sequence lacking annotated function across 127 cell lines, intended to buffer the insert from the accessibility of the lentiviral integration site. The vector was linearized with BamHI-HF and the 10.4-kb band gel-purified.

The library was amplified out of synthesis with primers 073123_Safe3_noTCphrfw and 073123_Safe3_noTCphrrv using Q5 Hot Start High-Fidelity 2X Master Mix at an annealing temperature of 67 °C, for a cycle number set by a parallel EvaGreen qPCR so that amplification stopped within the log-linear phase, and the 370-nt product was gel-purified.

Assembly was a two-fragment NEBuilder HiFi reaction of 500 ng linearized vector with 53.4 ng library amplicon, a threefold molar excess, at 50 °C, with a vector-only control in parallel. The assembly was isopropanol-precipitated with GlycoBlue and resuspended in 8.25 µL EB. Insert occupancy was checked by colony PCR on 8 to 16 colonies with 052323_Safe3PCR_upfw and 052323_Safe3PCR_dwnrv: more than 90% of clones gave the 372-bp insert product rather than the 242-bp empty-vector product. The library was then electroporated into Endura electrocompetent cells in 1-mm cuvettes at 1,800 V, 10 µF and 600 Ω across four electroporations, recovered, grown overnight in 400 mL LB with ampicillin and maxiprepped. Plating a 40,000-fold dilution of the pooled electroporation gave more than 100-fold coverage of the 7,499 members.

### Lentivirus production, concentration and titration

HEK293FT cells were plated at 1.5 × 10^7^ per 15-cm plate and transfected the following day at 50 to 60% confluence with 13.0 µg transfer plasmid, 9.7 µg pMDLg/pRRE, 6.5 µg pRSV-Rev and 3.3 µg pVSV-G complexed with 98 µL TransIT in OptiMEM. Medium was replaced 8 h after transfection, and supernatant was collected at approximately 24, 48 and 72 h, pooled, and filtered through a 0.45-µm filter.

Virus was concentrated with Lenti-X Concentrator at one volume per three volumes of filtered supernatant, held at 4 °C for 1 h to overnight, pelleted at 1,500 × g for 45 min at 4 °C, resuspended in DMEM with 10% FBS, aliquoted and stored at −80 °C. Titration was performed on frozen aliquots in 24-well format at 8 × 10^4^ HepG2 TASOR-KO cells per well across a dilution series, scoring G418 resistance. The dose carried into the screen was the one giving approximately 50% infection efficiency (Poisson λ = 0.69, so roughly 31% of transduced cells receive more than one integrant), which limits the number of cells receiving more than one integration, scaled 78-fold from the titration well to the 6.25 × 10^6^ cells of a 15-cm plate.

### Transduction, selection and replicate structure

Four replicates were transduced, each as a separate 15-cm plate of 6.25 × 10^6^ HepG2 TASOR-KO cells, in medium containing polybrene at 8 µg/mL final, from a single pooled virus preparation. Selection in DMEM with 10% FBS and 500 µg/mL Geneticin/G418 began 48 h after transduction and continued for at least five days and two splits, until a no-virus control plate was completely dead. Nuclei were prepared once each selected culture exceeded 75% confluence in 15-cm format, at least eight days after transduction.

The two plasmid-library samples, CL63 and CL64, were carried through amplicon preparation and sequencing without deaminase treatment and give the pre-treatment substitution background. Each was sequenced separately.

### Nuclei preparation and DddA treatment

1 × 10^7^ cells per replicate were trypsinized, washed in ice-cold PBS and counted. Nuclei were released in 500 µL ice-cold ATAC lysis buffer (10 mM Tris-HCl pH 7.5, 10 mM NaCl, 3 mM MgCl2, 0.1% IGEPAL CA-630, 0.01% digitonin, 0.1% Tween-20) for 3 min on ice; lysis was stopped with 4 mL RSB containing 0.1% Tween-20 and nuclei were pelleted at 500 × g for 10 min at 4 °C.

Each nuclear pellet was resuspended in a 500-µL reaction containing 1× ATAC-seq buffer (10 mM Tris-HCl pH 7.5, 5 mM MgCl2, 10% dimethylformamide), 0.01% digitonin, 0.1% Tween-20, 20 µL uracil glycosylase inhibitor (NEB M0281) and 0.5 µM DddA, the double-stranded DNA cytosine deaminase, expressed and purified in-house as described previously^16^. The reaction was incubated at 37 °C for 60 min with gentle mixing every 10 to 15 min. No separate quench was used; DNA was purified immediately on a Zymo Genomic DNA Clean & Concentrator-25 column, eluted in 100 µL water at 60 to 70 °C and quantified by NanoDrop. The uracil glycosylase inhibitor preserves the deamination product as uracil until amplification.

DddA deaminates the cytosine of a TC dinucleotide; the same event reads on the opposite strand as a G-to-A change within a GA dinucleotide.

### Amplicon preparation and sequencing

Up to 20 µg of deaminated genomic DNA was amplified across the barcoded insert in PCR1 with Q5U Hot Start uracil-tolerant 2X Master Mix (NEB M0597), used in place of standard Q5 because the template carries uracil, at an annealing temperature of 65 °C for 18 cycles, at no more than 2.5 µg DNA per 100 µL of reaction. The PCR1 primers were equimolar mixes of five forward primers carrying 2 to 6 random nucleotides and four reverse primers carrying 2 to 5 random nucleotides between the Illumina read primer site and the library handle, staggering the start of each read to provide base diversity.

PCR1 product was column-purified and indexed in PCR2 with Q5 UltraII Master Mix and NEBNext Multiplex i5 and i7 primers at an annealing temperature of 72 °C, for a cycle number set by a parallel EvaGreen qPCR at two to three cycles below the Ct, with a floor of five cycles. Each sample carried a unique i5/i7 combination, and treated samples were pooled separately from untreated ones. Libraries were sized and quantified on an Agilent 2200 TapeStation with D1000 ScreenTape, pooled at equimolar ratios on the molarity of the roughly 375-nt band, and cleaned with a 0.8× SPRI bead purification. Libraries were sequenced on an Illumina NextSeq, with Read 1 of at least 150 nt, Read 2 of up to 150 nt, and 8-nt dual indices.

### Read assignment and position-level editing

Paired reads were trimmed off the 5′ primer footprint with cutadapt, discarding pairs in which it was absent, and the mates were merged with FLASH at a minimum overlap of 10 nt, a maximum of 130 nt and a mismatch ratio of 0.25. Each merged read was matched against the 190-nt designed sequences, the 9-nt barcode and its 181-nt insert together, by a 30-nt prefix lookup and otherwise by 12-nt anchors at six fixed positions; reads resolving to none or to more than one were discarded. A read of the expected length was accepted with at most three mismatches outside TC and GA contexts, and a read within 6 nt of that length was realigned allowing one contiguous gap and accepted under the same bound. For each insert, replicate and editable position, the editing fraction was the number of assigned reads carrying the expected substitution divided by the depth at that position; an exactly matching read contributes coverage across the insert and an indel-rescued read contributes its position-specific coverage. Only cytosines preceded by thymine and guanines followed by adenine within the insert were scored, and positions below depth 20 were excluded. The four treated replicates carried 5.5 to 6.5 million assigned reads each, a median of 531 to 626 reads per oligo. Per-sample read totals, depth and scored positions are in **Supplementary Table 2**.

### Insert-level accessibility score

A fixed positional mask excluded sites whose immediate sequence context differed between the two constructs being compared, applied through the 5-mer centered on the edited base. Insert positions 1 and 2 were excluded in every oligonucleotide, because their 5-mer reaches into the barcode, which differs between the two alleles of a pair. In both oligonucleotides of a reference/alternate pair, editable positions within 2 nt of the variant were excluded as well, so that both alleles are scored on the same positions. The mask was fixed by position and dropped 1,693 of the 53,563 editable sites shared within the 2,083 pairs (3.16%). Where the two inserts differ in length, a position is kept only if it aligns to the same genomic base in both, and the last two shared positions are dropped where one allele carries 3′ sequence the other lacks, because their 5-mer reaches past the shared region. The two alleles of an indel pair are therefore scored on the same genomic bases in the same 5-mer context.

Within each replicate, the retained site rates were summarized by their unweighted arithmetic mean. The insert-level score is the arithmetic mean of the available replicate scores. No background subtraction and no fitted sequence-context correction were applied. An insert’s replicate score is the mean over the positions that survived the depth threshold in that replicate, and its insert-level score averaged whichever of the four replicates have one; a pair is estimated from a single replicate and tested only from two. The per-site analyses required more: a position compared between alleles must have been a masked site shared by both alleles at depth 20 or better in all four replicates, with at least five such sites per pair. Per-insert scores, in each treated replicate and in each plasmid control, are in **Supplementary Table 1**.

### Controls, mutation series and quality control

Promoter and genomic safe-site controls were compared on their insert-level scores, and plasmid controls were scored identically and never averaged with treated replicates. Positive and negative controls separate at AUROC 0.999. Z′ is −0.82, because the positive controls spread widely, so AUROC is the statistic reported. Each mutation series mutant was divided by its sequence-matched wild type, and the 48 complete series were tested with two-sided paired Wilcoxon signed-rank tests over series: V = 15, P = 9.73 × 10^−13^ from wild type to 30 substitutions, and V = 349, 174 and 215 at P = 0.0135, 6.93 × 10^−6^ and 6.66 × 10^−5^ for the successive steps. Each mutant’s ratio to its wild-type sequence is in **Supplementary Table 1**.

### Endothelial cell screen

A second library of 1,500 oligonucleotides was synthesized to the design used for the main library: 300 housekeeping promoters, 300 genomic safe sites, and 50 of those promoters each carried through eighteen rounds of cumulative random substitution, adding 10 substitutions a round to a maximum of 180 of the 181 nt. The library was screened in TeloHAEC aortic endothelial cells in three treated replicates and one unedited plasmid-library control, and reads were assigned, filtered and scored by the procedures above. The forward primer was carried by the second read of each pair rather than the first, and the second read was therefore supplied to cutadapt as the leading mate, preserving the orientation in which phrase positions are numbered. Because the library contains no reference/alternate pairs, the positional mask excluded only insert positions 1 and 2, whose 5-mer reaches into the barcode. Safe-site oligonucleotides were depleted in the synthesized pool, in the plasmid control to the same degree as in the treated replicates; 155 of 300 reached the depth threshold, against 275 of 300 promoters. Cross-cell-type comparison was restricted to the 575 inserts scored in both screens, matched on their 181-nt sequence. Per-oligonucleotide design and scores, with the number of substitutions and the HepG2 score of the same insert, are in **Supplementary Table 3**.

### Endogenous ATAC-seq comparison

The endogenous target was HepG2 ATAC-seq experiment ENCSR291GJU, three ENCODE biological replicates^25^ and 592 million mapped reads, chosen as the deepest available reference; its replicates were separated by the program tags recorded on each read of the merged alignment. Tn5 insertion positions were counted in each insert’s corresponding 181-nt genomic window from mapped, nonduplicate reads at mapping quality 30 or better, shifting +4 on the plus strand and −5 on the minus strand, and normalized per million mapped reads^12,25^.

HepG2 genotypes were taken from the whole-genome calls released as ENCFF989GDN^26^. Library variants were lifted from hg38 to hg19 and the lifted base was checked against the reference before genotype assignment. At homozygous sites only the construct carrying the HepG2 allele was retained; at heterozygous sites both were retained; pairs with unresolved genotypes were omitted. Scores were averaged among retained inserts sharing an identical genomic window, giving one value per window, so n counts 3,770 windows from 5,575 oligonucleotides. The headline comparison uses only the genotype-matched inserts, and averaging every oligonucleotide at a window instead is reported only as a diagnostic. Of the 3,770 windows, 1,224 come from the *LDLR* promoter and lipid-GWAS designs, where both alleles are averaged rather than genotype-matched. Extending genotype matching to those windows leaves the correlation at 0.581 over 3,701 windows; dropping them gives 0.630 (95% CI 0.601–0.655) over 2,546, an interval that overlaps the primary estimate. At homozygous caQTL variants the allele HepG2 carries correlates with ATAC-seq at 0.55, against 0.33 for the allele it lacks, a gap of +0.221 (95% CI, 0.167–0.274) that falls to +0.023 in the non-caQTL panel. Per-window scores and ATAC-seq counts, with the HepG2 genotype and how each window was formed, are in **Supplementary Table 4**.

Replicability was compared as the Spearman correlation between single replicates over windows measured in all replicates, averaged over the six varACCESS replicate pairs and the three ATAC-seq replicate pairs. Depth dependence was measured by binomial thinning of varACCESS counts at fractions from 0.01 to 1 with three seeds. For per-event comparisons, varACCESS was thinned by whole reads, preserving the correlation of edits within a read, and ATAC-seq by insertions.

### Allelic effects and significance testing

Within each replicate, the allelic difference is the alternate-insert score minus the reference-insert score, and the reported effect is the mean of those replicate-level differences. Within each replicate the log2 allelic ratio is the log2 of the alternate insert’s score over the reference insert’s score; no pseudocount is added, and a replicate in which either score is zero contributes to the difference but not to the ratio. The pair’s value is the mean over the replicates that have one. These are relative editing effects on the integrated construct and are not fold changes in endogenous ATAC-seq signal.

Allelic differences were tested with a variance-moderated t-test^27^ on the replicate-level differences, as in replicate-level tests of allelic library effects in reporter libraries^6,28^. A pair is scored when both of its inserts pass the depth threshold, and tested when the moderated t statistic returns a P value. Of the 2,100 designed pairs, 2,083 are scored (1,040 caQTL and 1,043 non-caQTL) and 2,078 are tested (1,036 and 1,042). Directional comparisons against the published effect use the 1,040 scored caQTL pairs. The prior variance was modeled as additive natural cubic splines with four degrees of freedom each in log pair depth, log pair-mean score and log editable-position count over masked sites, giving a fitted prior of 70.2 degrees of freedom. With four replicates each test carries 73.2 degrees of freedom, 3 residual plus that prior. Pairs with fewer than two replicates were estimated but not tested. With four replicates, half of pairs are called once the log2 allelic ratio reaches 0.22 to 0.25 in absolute value, a 17 to 19% change in editing, and more than 90% once it reaches 0.65. Per-pair estimates, tests and calls are in **Supplementary Table 5**.

Calibration used replicate-only contrasts. For a pair with four replicates and replicate-level allelic differences d, each contrast is (dᵢ + d◻ − d◻ − d◻)/2 with its variance from the two within-half differences, carrying 2 degrees of freedom, and is passed through the same moderated t-test at the same prior. These are orthogonal replicate contrasts over all three two-versus-two partitions of the four replicates, which remove any shared allelic effect while retaining replicate variation. Over 6,198 null contrasts at the deployed prior, the genomic inflation factor was 1.04, the observed-to-expected rates below P = 0.05, 0.01 and 0.001 were 1.00, 1.11 and 1.77, and there was one Benjamini–Hochberg rejection, in one of the three partitions. Refitting the prior on the null contrasts themselves gave an inflation factor of 1.02 with a P < 0.001 ratio of 2.90 and one rejection in one partition. Both arms are reported because their extreme tails differ.

### Published caQTL comparison

The benchmark used liver caQTL effects from 138 donors^3^, joined on variant and peak together, because a lead variant can lead several peaks. The published beta is the FastQTL slope of inverse-normal-transformed accessibility on alternate-allele dosage, in between-donor standard deviations per alternate allele; it is already alternate-oriented and was not flipped. Its units differ from an allelic editing difference, and the panel holds no published effect with |beta| below 0.745, leaving an empty band through zero, so only directional agreement is assessed. Call rate increases across quintiles of |beta|, 0.413, 0.333, 0.464, 0.502 and 0.541, though not monotonically (Cochran−Armitage z = +3.88, equivalently chi-square = 15.1 on 1 degree of freedom, P = 1.1 × 10^−4^); the span is 0.21 over a three-fold range of published effect.

In HepG2, allelic ATAC-seq imbalance was counted at heterozygous variants from the same alignments, one count per fragment, at mapping quality 30 and base quality 20 or better, and expressed as log2((ALT + 0.5)/(REF + 0.5)) at sites with at least 10 fragments; reference-mapping bias was negligible (median reference fraction, 0.500). The head-to-head comparison uses all 244 heterozygous caQTL variants meeting that coverage threshold, unconditioned on either assay’s own significance. A second benchmark used the allelic ratios reported by an earlier RASQUAL analysis of 20 liver donors^2^, on hg19, joined to the library variants after liftover and compared as a signed rank correlation and a sign agreement over the 770 variants carrying both values. That study draws on the same liver donor collection as the 138-donor analysis, so the two benchmarks are not independent of one another.

### Motif analysis

Both alleles of every pair were scanned on both strands against a background taken from the base composition of the benchmark inserts, with the FIMO pseudocount p′ = (p + 0.1b)/1.1 and exact P values by dynamic programming over columns; a variant-altered hit is a matrix, position and strand reaching the threshold on one allele and not the other, and the motif change is the difference in score in bits between the alleles. Alleles were scanned with 781 JASPAR 2024 CORE vertebrate matrices^29^ at P < 1 × 10^−4^, giving 9,351 variant-altered hits across 1,722 of the 2,100 designed benchmark pairs. Each pair was summarized by its largest motif change of at least 2 bits among matrices whose regulator has a HepG2 experiment in ReMap 2022^30^, and the direction of that change was compared with the sign of the measured allelic effect. Candidate mechanisms additionally required a HepG2 ChIP-seq peak for that factor at the variant and agreement of at least two of the published liver beta, the 20-donor allelic ratio and the HepG2 allelic imbalance; GWAS colocalizations are those reported in the source study’s supplementary tables^3^. **Extended Data Figs. 5b** and **8b** score matrices as log-odds against a uniform background in bits, drawing a matrix only where one allele reaches 0.80 of its score range, so the factors named there need not be hits of the P < 1 × 10^−4^ scan. The largest motif changes per pair are in **Supplementary Table 5**.

### *LDLR* promoter application

The *LDLR* promoter set comprised 260 designed single-nucleotide variants on 185 wild-type inserts, of which 257 were tested; the three untested variants share a wild-type insert with too few assigned reads to reach the depth threshold at any editable position. Pairs were matched by insert sequence and scored under a mask fixed per pair by the same rules as the benchmark panels. Pairs were tested with the benchmark’s moderated t-test at the prior fitted on the benchmark panels, evaluated at each pair’s own depth, score and editable-position count. Variants sharing a wild-type insert are positively dependent; confidence intervals are clustered on the wild-type oligonucleotide, but the P values are not corrected for this dependence. Per-variant results, with the saturation-mutagenesis coefficients and both AlphaGenome outputs, are in **Supplementary Table 6**.

The independent comparison used the full-precision log2 alternate/reference coefficients of the two HepG2 libraries of a published saturation MPRA of this promoter, over GRCh38 chr19:11,089,231–11,089,548, joined on position and alleles, with their mean as the comparison value^8^. A variant significant in both assays is one with P < 0.05 in both MPRA libraries with the same sign and a varACCESS call. The 260 variants were nominated from AlphaGenome’s predicted effect on liver *LDLR* RNA, the mean of its HepG2, liver and hepatocyte values: the 100 ranked lowest, the 100 ranked highest and the 60 ranked nearest zero. The classes are rank selections rather than thresholds, and the accessibility prediction compared in Fig. 2g is a separate output of the same model.

Promoter element coordinates are given in hg38. Repeat 1 lies at chr19:11,089,353–11,089,368, the SRE-1 decamer within repeat 2 at chr19:11,089,391–11,089,400, and the proximal Sp1 site within repeat 3 at chr19:11,089,407–11,089,414, with repeat 3 extending to chr19:11,089,419; the MANE Select transcription start site is at chr19:11,089,463. SRE-1 was located by exact string match of the published decamer against the hg38 sequence, the only plus-strand occurrence within 20 kb of that site. Three variants named in the literature fall where this placement predicts: the repeat-1 three-base deletion, the repeat-2 mutation −59C>T, and the repeat-3 Sp1 mutation T-45C at chr19:11,089,411.

### Sequence-model predictions

Allelic predictions were computed outside this repository and are read as given. AlphaGenome was queried through its hosted API for HepG2 ATAC (EFO:0001187) over a 16-kb window, averaged across the central 181 nt, on 11 August 2026. Cherimoya predictions are from the pretrained CATv1 release (programmable-genomics/CATv1 on Hugging Face, snapshot 64a1d0c3e027d8b745e9772c0c770a91b06d3a5f, package cherimoya 0.2.0), five folds over a 2,114-nt window. Both models are trained on public chromatin accessibility with ENCODE HepG2 ATAC in the corpus, and the CATv1 checkpoints are fitted on ENCSR042AWH, HepG2 ATAC from the cell line the assay is run in, so neither model is an independent observer of the quantity varACCESS measures.

### Lipid-trait GWAS panel

The library carried 1,053 variants at 18 lipid-trait GWAS loci as reference and alternate inserts, 1,018 of which were tested. Pairs were scored and tested exactly as the *LDLR* promoter set was. Published caQTL status at these variants is taken from the same 138-donor liver study as the benchmark panel, joined on variant and peak. Per-variant results, with the MPRA, base-editing and CRISPRi measurements made at the same variants, are in **Supplementary Table 7**.

### Statistics and reproducibility

A biological replicate is an independent transduction of the pooled library into a separate plate of HepG2 TASOR-KO cells, carried through selection, nuclei preparation, deaminase treatment, amplicon preparation and sequencing separately; the four replicates share a parent cell stock and a single pooled virus preparation. The two plasmid-library samples are unedited controls rather than replicates and are never averaged with them. The replicate is the unit of analysis throughout: reads and editable positions were never treated as independent observations. Exclusions follow fixed rules rather than inspection: editable positions below depth 20 are not scored, pairs measured in fewer than two replicates are estimated but not tested, and windows whose HepG2 genotype is unresolved are omitted from the endogenous comparison.

Tests are two-sided, except the comparison of treated against plasmid controls in **Extended Data Fig. 1**. Benjamini-Hochberg correction was applied within four families: the caQTL and non-caQTL pairs jointly, the LDLR promoter variants, and the lipid-trait GWAS single-nucleotide variants and indels separately; a call is q < 0.05. Mutation series were compared with paired Wilcoxon signed-rank tests on each mutant’s ratio to its own wild type, control separation with the area under the receiver operating characteristic curve, and the trend in call rate across quintiles of published effect with the Cochran-Armitage test.

Correlations are Spearman’s rho unless stated otherwise, computed pairwise over the items carrying both values. Confidence intervals on correlations are bootstraps over the unit of the comparison, 2,000 draws in each case: genomic windows for the endogenous ATAC-seq comparison, and clusters of variants sharing a wild-type insert for the *LDLR* promoter. Sample sizes are given per panel in the figure legends. Random seeds are fixed in the analysis code, and depth-dependence curves use three seeds per thinning fraction. No statistical method was used to predetermine sample size: the library is the 7,499 oligonucleotides synthesized, and each panel’s size follows the selection rules given above. No randomization or blinding was performed: every library is a single pooled population measured in one culture per replicate, with allele identity read from sequencing barcodes by fixed code.

## Data availability

Sequencing data will be deposited at GEO. The library design and its 181-nt inserts, the per-position edit counts, the insert-level scores, the allelic estimates and the figure source data will be deposited at Zenodo (10.5281/zenodo.24847409). Supplementary Tables 1–7 accompany this manuscript and carry the library design, the per-insert scores, the endothelial cell screen, the per-window endogenous comparison, the per-pair allelic results and the two applications. Public comparison datasets are identified above. Liver caQTL effect sizes and liver ATAC peak counts are from Currin et al. 2025 (doi:10.1101/gr.279741.124, Zenodo 15025748); the 20-donor allelic ratios are from Currin et al. 2021 (doi:10.1016/j.ajhg.2021.05.001); HepG2 ATAC-seq is ENCODE experiment ENCSR291GJU and HepG2 genotypes are ENCODE file ENCFF989GDN (Zhou et al. 2019, doi:10.1093/nar/gkz169); the *LDLR* saturation mutagenesis is Kircher et al. 2019 (doi:10.1038/s41467-019-11526-w); motifs are JASPAR 2024 CORE vertebrates and ChIP-seq peaks are ReMap 2022.

## Code availability

The analysis code reproducing every figure is available at https://github.com/pinellolab/varACCESS under AGPL-3.0 and will be available at Zenodo (10.5281/zenodo.24847409). The scripts that assign amplicon reads to inserts and count per-position editing, score each insert under the fixed context mask, call allelic effects, and count Tn5 insertions in the matched genomic windows are included in the same repository. Analyses used varACCESS v1.0.0, whose pinned environment is given in full in the repository lockfile: Python 3.11.0 with NumPy 1.26.4, pandas 2.2.3, SciPy 1.17.1, statsmodels 0.14.3, patsy 0.5.6, pysam 0.22.1, pyliftover 0.4.1, pyarrow 25.0.1, openpyxl 3.1.5, Biopython 1.84, logomaker 0.8.7, Pillow 10.4.0, and Matplotlib 3.9.2.

## Acknowledgments

The authors thank Jayoung Ryu, Basheer Becerra, and Zhijian Li for help on data analysis.

## Author Contributions

R.I.S. and E.G. developed the varACCESS methodology. J.D. and R.I.S. designed the library.

J.R. and E.G. designed and performed the HepG2 experiments. J.J.-R. performed the endothelial cell screen and its initial analysis. T.Y. and J.Z. implemented read mapping and preprocessing.

J.D. performed the computational analyses and prepared the figures, with input from L.P. J.D., L.P., and R.I.S. wrote the manuscript. All authors reviewed and approved the final manuscript. G.L., L.P., and R.I.S. supervised the project.

## Extended Data Figures

**Extended Data Fig. 1.**
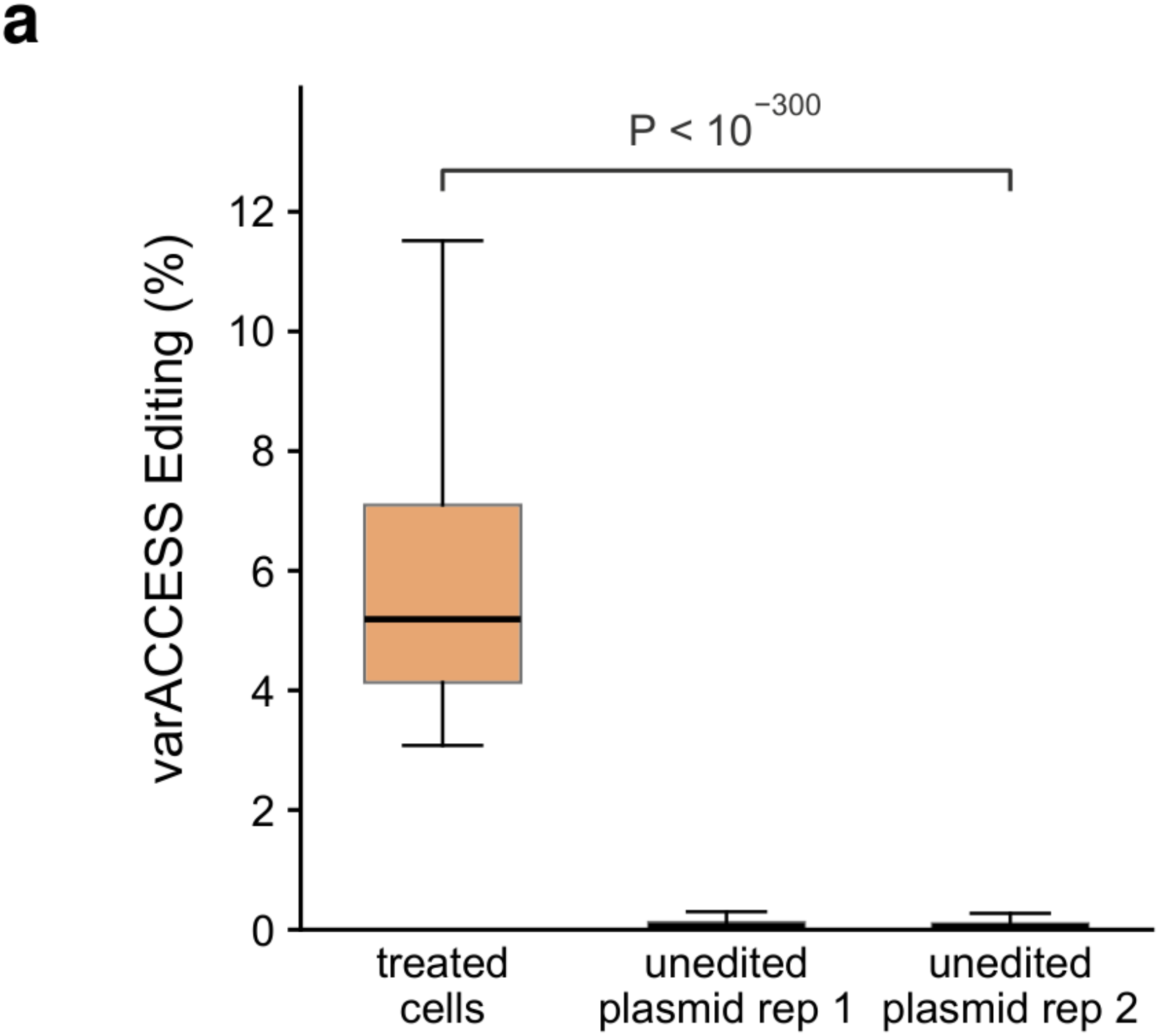
Specificity of the editing signal. Masked editing score of every sequence measured in the treated cells and in both unedited plasmid libraries (n = 6,323 sequences scored in all three), as a percentage. The plasmid libraries went through the same cloning, sequencing and read assignment but never saw the deaminase; they are controls rather than replicates and are scored one at a time. Every sequence scores higher in the treated cells than in either control (one-sided Wilcoxon signed-rank test over sequences, P below double precision), with a treated median of 5.19% against control medians of exactly 0, and 2,080 and 2,335 sequences carry no plasmid edit at any kept position. Boxes, median and interquartile range; whiskers, 5th and 95th percentiles; outliers not drawn.

**Extended Data Fig. 2.**
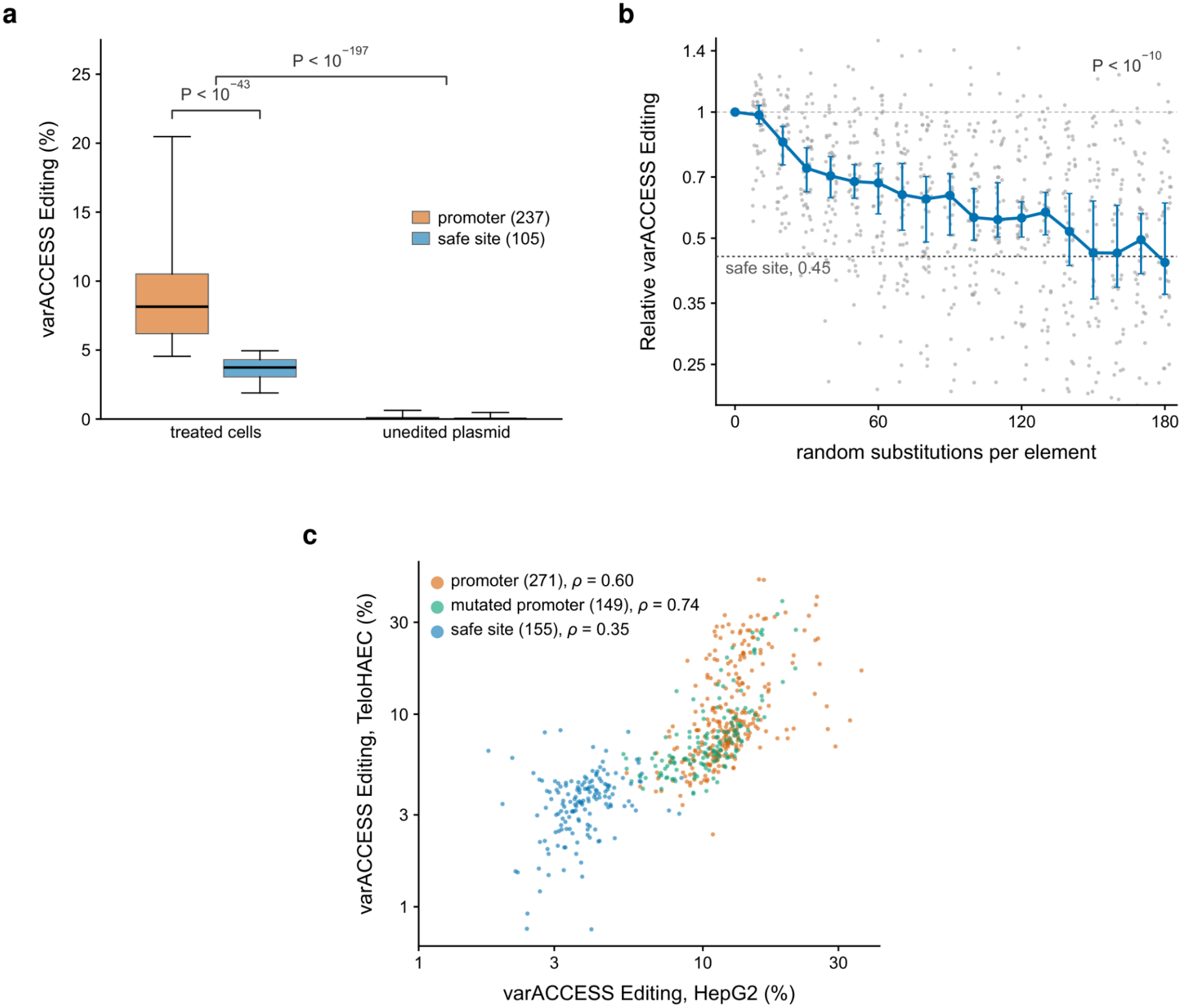
varACCESS in TeloHAEC endothelial cells. A 1,500-oligonucleotide library of 300 promoter positive controls, 300 safe-site negative controls and 50 promoter mutagenesis series, screened in TeloHAEC aortic endothelial cells in three replicates and scored as in HepG2. **a,** Editing by control class in the treated cells and in the unedited plasmid library they were transduced with (n = 237 promoters and 105 safe sites). Promoters and safe sites separate at AUROC = 0.970 (medians 8.15% and 3.74%; P < 10−43, one-sided Mann–Whitney U test), and editing exceeds the plasmid background in 99.92% of the 1,206 oligonucleotides scored in both (P < 10−197, one-sided Wilcoxon signed-rank test). Every box is drawn over the oligonucleotides scored in both materials; boxes, median and interquartile range; whiskers, 5th and 95th percentiles; brackets, the two P values. **b,** Editing of each mutagenesis member over its own wild type, against the number of substitutions it carries, for the 48 series with a scored wild type. Points, one series per rung; line, median over series with a 95% bootstrap interval over series; the wild type carries no substitutions and is 1 by construction. The axis is log2, as in Fig. 1d, which draws the same quantity over the first three rungs. Editing falls from 0.98 at 10 substitutions to 0.44 at 180 (P < 10−10, two-sided paired Wilcoxon signed-rank test over the 45 series carrying both rungs). Dashed, the level a fully mutated promoter would reach if it read as a negative control, 0.452. **c,** The 575 inserts assayed in both cell types, matched on sequence; Spearman correlation within each class is in the key. Safe sites are depleted in this library’s oligonucleotide pool rather than in the cells, so 105 of 300 are scored in **a**.

**Extended Data Fig. 3.**
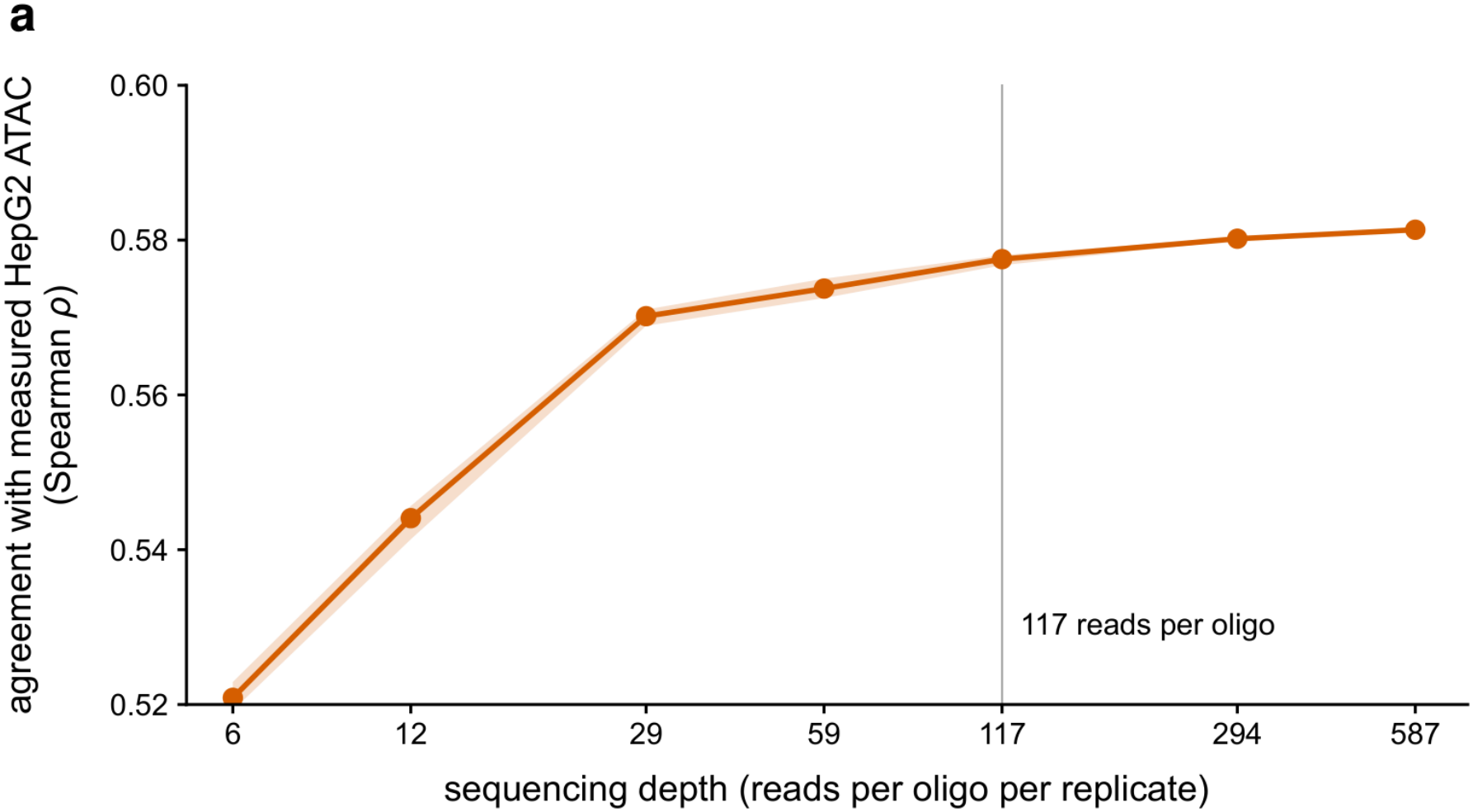
Dependence of agreement on sequencing depth. Spearman correlation between the masked score and merged HepG2 ATAC-seq (ENCODE ENCSR291GJU) over the same 3,770 genotype-matched 181-nt windows, against the depth the library was thinned to. Line, mean over three thinning draws; band, their range; the four treated replicates are thinned together in each draw and the ATAC-seq side is left at full depth. Agreement reaches 99% of its full-depth value of ρ = 0.581 at 117 reads per sequence per replicate, and 95% of it at 29.

**Extended Data Fig. 4.**
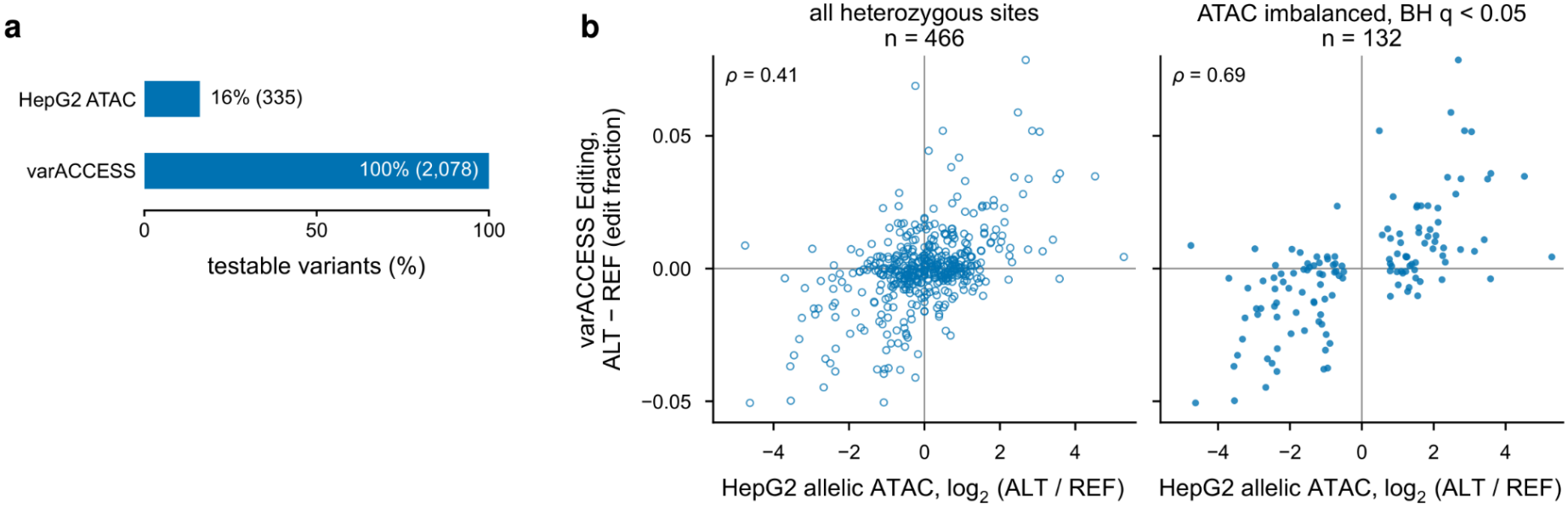
Comparison with allele-specific ATAC at heterozygous sites in HepG2. **a**, The share of the 2,078 caQTL and non-caQTL variant pairs each assay can test. varACCESS measures both alleles of all of them; HepG2’s own ATAC-seq reaches 335 (16.1%), because the cell is heterozygous at only 582 and only 335 of those carry 20 or more allele-informative fragments. The ATAC-seq library is much deeper, with approximately 592 million mapped reads, so the limitation is the cell’s genotype and the fragments over each base rather than sequencing depth. The comparison in **b** uses the less stringent threshold of 10 fragments, which 466 of the 582 meet. **b,** varACCESS allelic effect against the allelic ratio in HepG2 ATAC-seq, log2((ALT + 0.5) / (REF + 0.5)), at heterozygous sites covered by at least 10 fragments. Left, all 466 such sites (Spearman ρ = 0.41); right, the 132 whose own imbalance is significant (two-sided binomial test against 0.5, Benjamini–Hochberg q < 0.05; ρ = 0.69). The split is on the ATAC-seq axis alone, so it selects sites where that axis is measured well enough to be read as an effect, not sites with a varACCESS effect. Reference mapping bias is negligible (median reference fraction 0.500).

**Extended Data Fig. 5.**
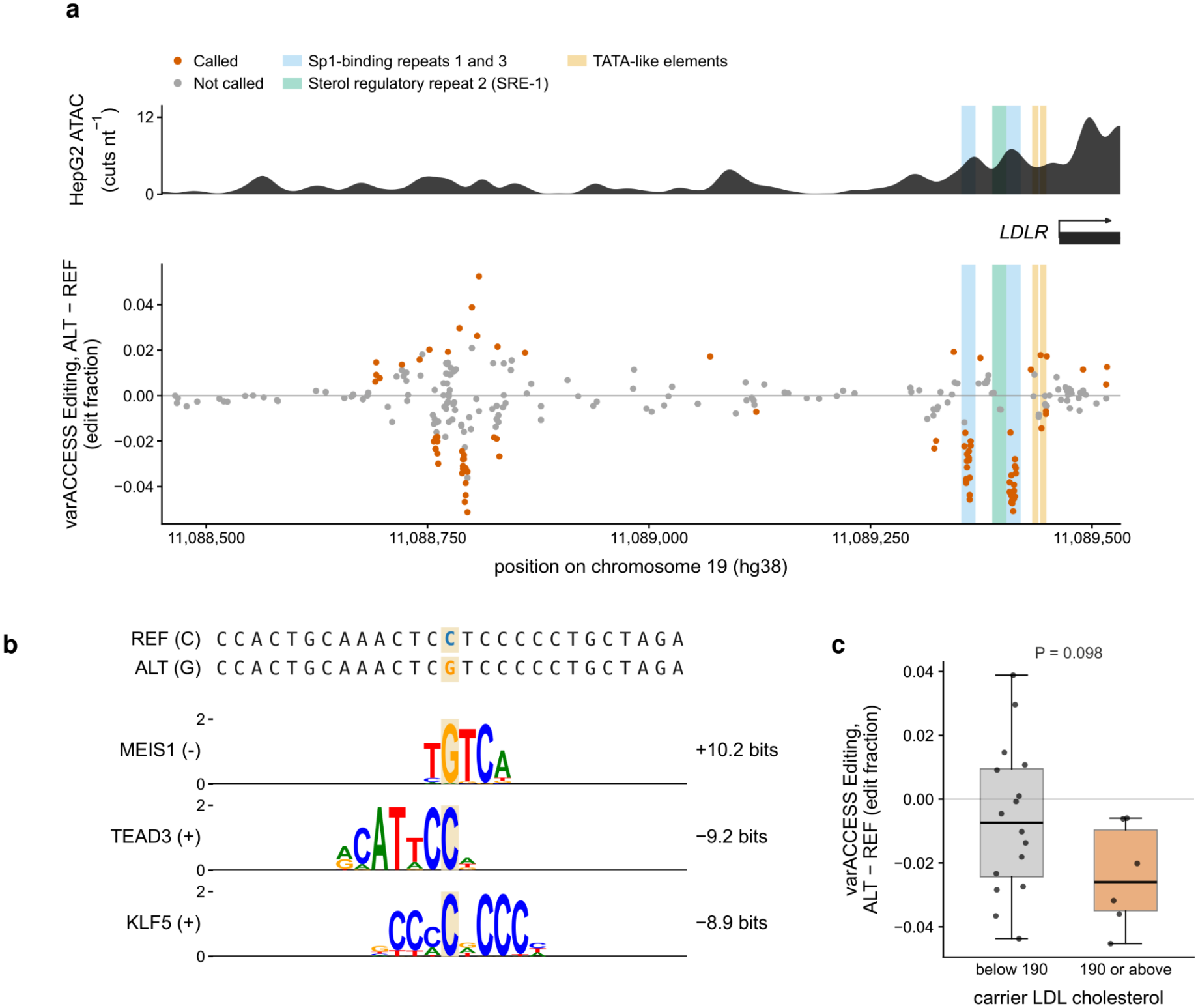
varACCESS effects across the LDLR promoter. **a**, Top, Tn5 insertion density in HepG2 over the promoter (ENCSR291GJU, 2,987 insertions in the window, Gaussian smoothing σ = 10 nt), counted as the accessibility target is counted. Middle, the LDLR MANE Select transcript NM_000527.5: transcription start at chr19:11,089,463, the arrow of its plus-strand direction, and the part of exon 1 the window holds. Bottom, allelic effect of each of the 257 tested promoter SNVs against its hg38 position; orange, the 88 called at a 5% false discovery rate. Shading, the promoter elements keyed above: Sp1-binding repeats 1 and 3, sterol regulatory repeat 2 (SRE-1), and the two TATA-like sequences. **b,** The two alleles of chr19:11,089,410:C:G (ALT − REF = −0.047, q = 1.1 × 10−15) written out base by base, and under them the three JASPAR 2024^29^ matrices whose best match over the variant changes most between the alleles, each as an information-content logo in the orientation and frame it matches. Printed at the right, the change in log-odds in bits: MEIS1 +10.2, TEAD3 −9.2, KLF5 −8.9. This is sequence and not measurement: a logo says a factor could bind, never that it does. **c,** Allelic effect of the 22 promoter variants with at least one UK Biobank carrier, split by whether those carriers’ adjusted LDL cholesterol reaches 190 (16 below, 6 at or above; P = 0.098, two-sided Mann–Whitney U test). Descriptive and exploratory: the variant rather than the person is the unit, the 6 variants are carried by 8 people in total, 10 of the 22 values come from a single carrier, and the units and covariate adjustment behind the carrier phenotype are not documented in the source. Boxes, median and interquartile range; whiskers, full range; points, variants.

**Extended Data Fig. 6.**
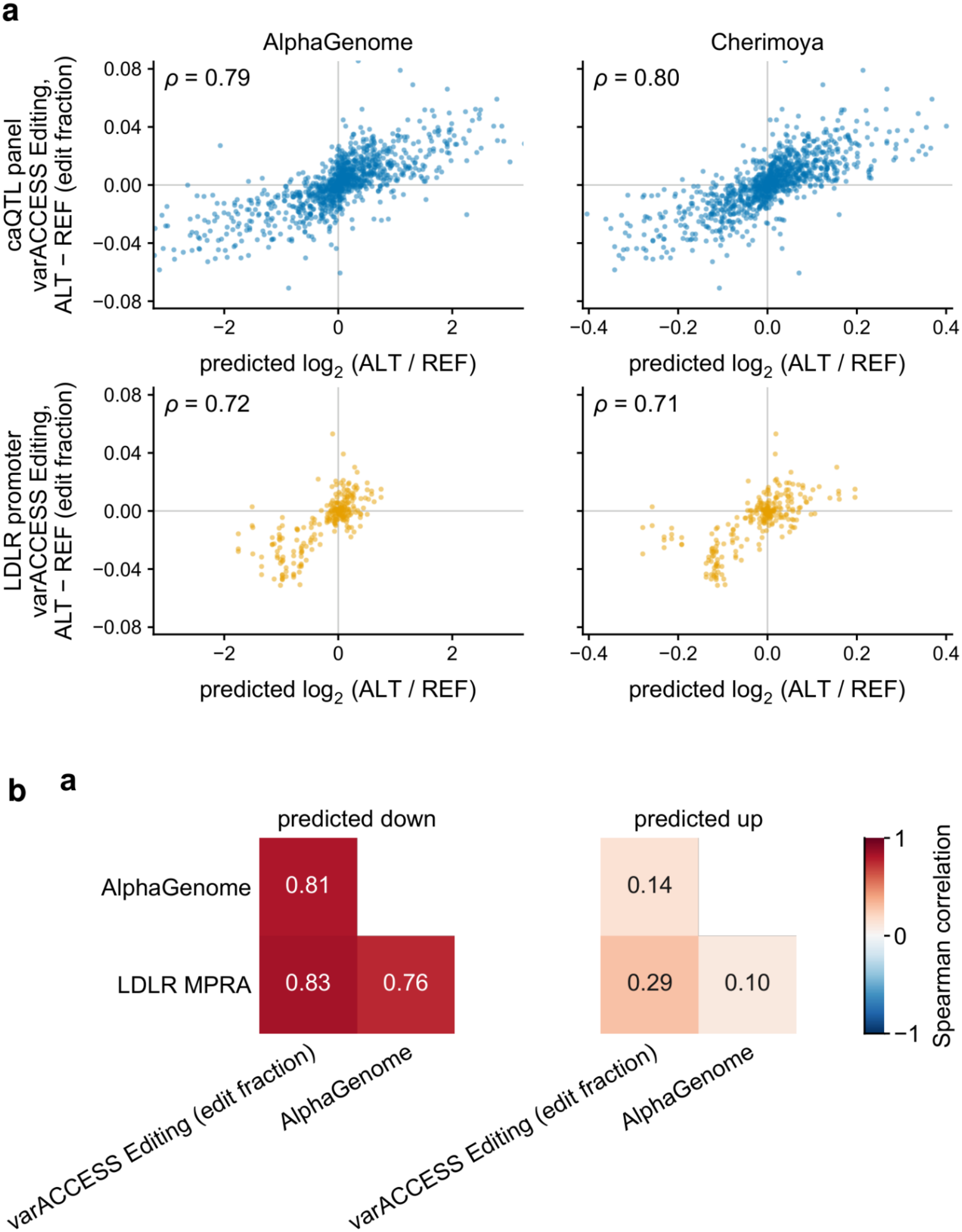
Comparison with sequence-model predictions. **a**, varACCESS allelic effect against each model’s predicted allelic change in HepG2 ATAC, over the caQTL panel (n = 1,040 pairs; Spearman ρ = 0.79 for AlphaGenome and 0.80 for Cherimoya) and over the LDLR promoter (n = 257; 0.72 and 0.71). **b,** Pairwise rank correlations between varACCESS, the AlphaGenome score the LDLR promoter variants were nominated on, and the Kircher et al. 2019 saturation MPRA^8^, over the 98 variants carrying all three measurements, within the predicted-down class (n = 53) and the predicted-up class (n = 37). That nomination score is AlphaGenome’s predicted effect on LDLR expression, not on accessibility, so this panel compares three quantities and not two; the predictions in **a**, and in **Extended Data** Fig. 7d, are predicted HepG2 ATAC. The predicted-neutral class is a designed negative control whose score is zero by construction and only 8 of whose variants fall inside the MPRA element, so it is not drawn. Neither model is an independent observer of what varACCESS measures: both are trained on public chromatin accessibility with ENCODE HepG2 ATAC in the corpus, and the caQTL panel was selected at |β| ≥ 0.745, which favours any sequence-based predictor. These are concordance statements and not validations.

**Extended Data Fig. 7.**
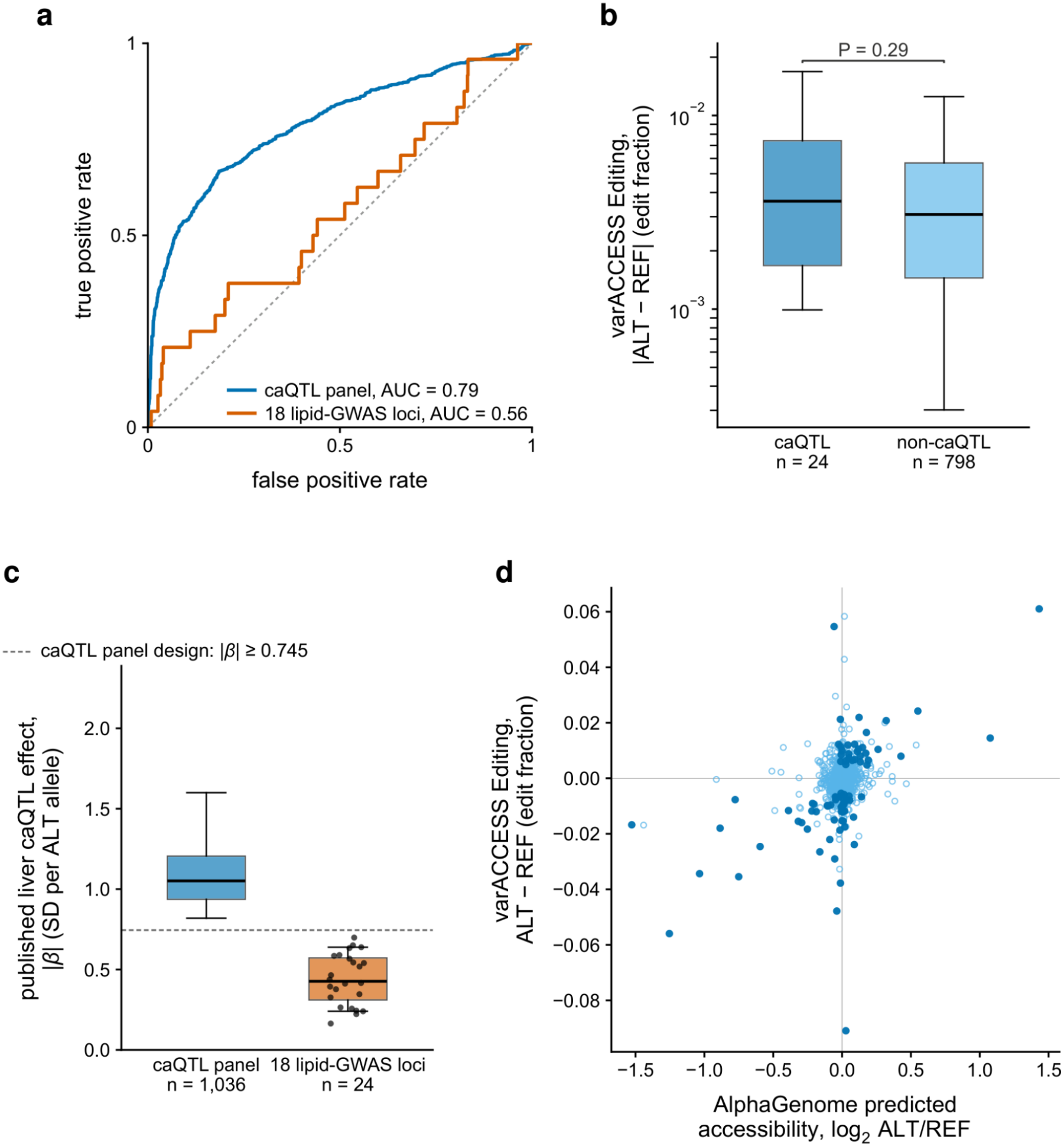
Separation of published liver caQTLs, their published effect sizes, and model agreement at the lipid-GWAS loci. **a**, Receiver operating characteristic for separating published caQTLs from non-caQTLs on absolute allelic effect alone, for the designed caQTL panel against the non-caQTL set (AUC = 0.79; n = 1,040 and 1,043 pairs) and for the lipid-GWAS variants against theirs (AUC = 0.56; n = 24 and 798). **b,** Absolute allelic effect of the lipid-GWAS variants by published caQTL status (medians 0.0036 and 0.0031; P = 0.29, two-sided Mann–Whitney U test; AUROC = 0.563). Boxes, median and interquartile range; whiskers, 5th and 95th percentiles. **c,** The published effects themselves, |β| in inverse-normal between-donor standard deviations per alternate allele (Currin et al. 2025)^3^, for the caQTL benchmark panel (n = 1,036, median 1.05) and for the 24 lipid-GWAS variants Currin calls caQTLs (median 0.43, points). The two sets do not overlap: the benchmark panel was designed at |β| ≥ 0.745 (dashed line) and every lipid-GWAS caQTL falls below it, at a median half the size, which is what the weaker separation in **a** and **b** reflects. **d,** varACCESS allelic effect at the lipid-GWAS variants against the AlphaGenome predicted allelic change in HepG2 ATAC, over the 999 tested variants that carry a prediction (Spearman ρ = 0.21), with the 81 of those called at a 5% false discovery rate drawn filled (ρ = 0.63). Most of these variants were nominated by trait association rather than by an accessibility signal, so the cloud at the origin is the expected result.

**Extended Data Fig. 8.**
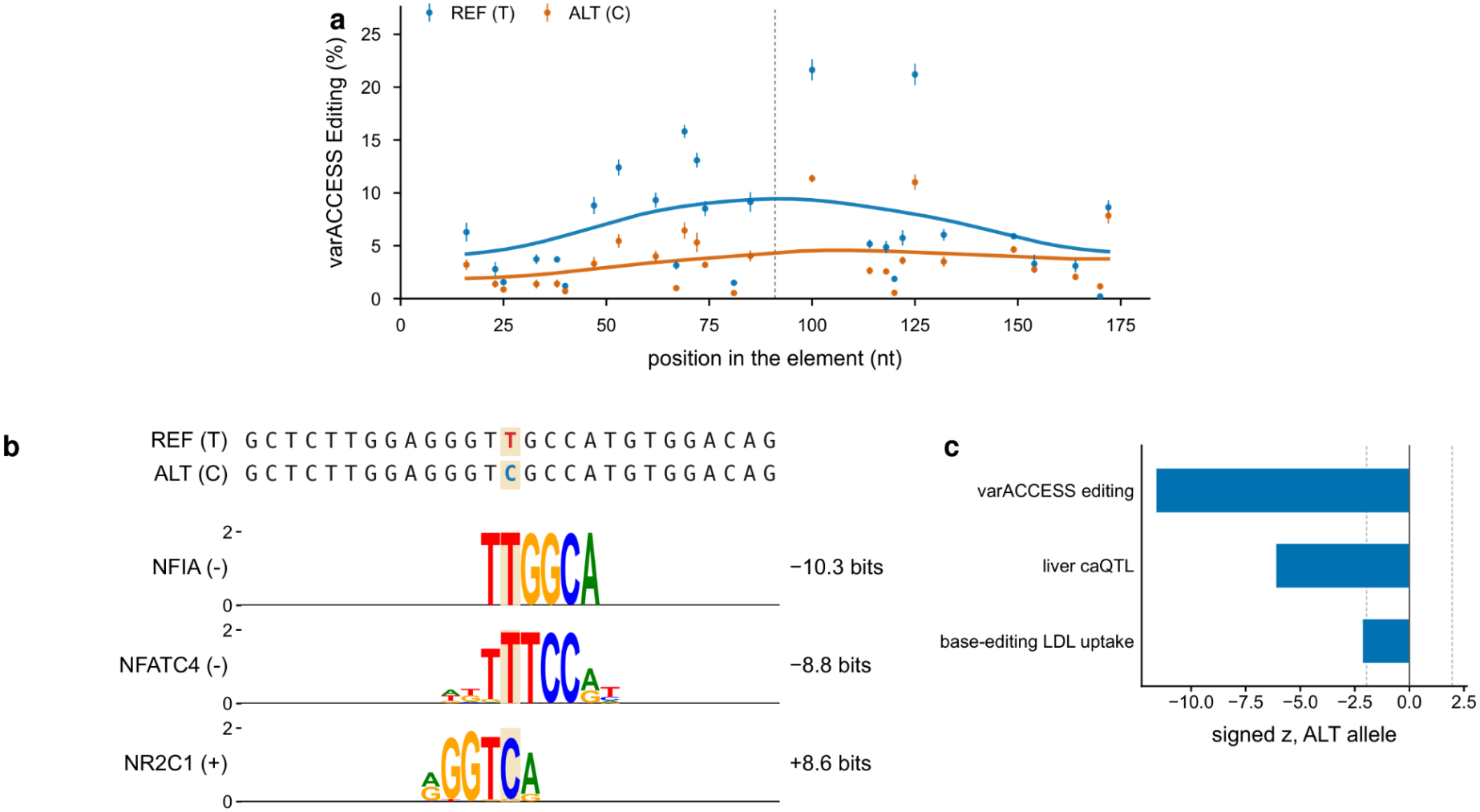
**rs194749, a lipid-GWAS variant at the ZFP36L1 locus. a,** Editing at each measured position of the two alleles of chr14:68,807,188:T:C, with a running mean through them (σ = 20 nt); 27 positions are kept on each allele, at means of 6.99% and 3.55%. The variant sits at position 91 (dashed line). Only TC and GA positions carry a measurement, positions between them are unmeasured rather than zero, and sites the fixed context mask drops are not drawn. Error bars, standard error over the four treated replicates. **b,** The two alleles and their three most-changed JASPAR 2024^29^ matrices, drawn as in Extended Data Fig. 5b: ALT − REF = −0.034 at q = 1 × 10−15, with NFIA −10.3, NFATC4 −8.8 and NR2C1 +8.6 bits. **c,** Direction of the three measurements that cover this variant, as a signed z toward the alternate allele: varACCESS (t = −11.6), the published liver caQTL (β = −0.416 per alternate allele, z = −6.1) and a base-editing LDL-uptake screen (z = −2.13). Dashed lines, |z| = 2. The three share a sign and an ordering, not a scale, so the axis is not a comparison of magnitudes between bars.

