## Supplementary Information for "Pooled measurement of genetic variant effects on chromatin accessibility through deaminase recording with varACCESS"

### Supplementary Notes

#### Supplementary Note 1: Limitations of the caQTL benchmark

The caQTL set was selected for strong published associations, so its recovery rate describes rediscovery within a selected panel. The non-caQTL set holds variants with no detected association in a 138-donor study, and their allelic effects are smaller (median |log2FC| 0.082 against 0.250). Stratifying on pair depth, insert GC content and editable-position count widens the detection gap, with Mantel–Haenszel odds ratios of 6.31 (4.97–8.00), 6.94 (5.42–8.87) and 5.39 (3.85–7.55) against a crude 4.63, but it addresses composition and not the selection at |beta| ≥ 0.745. Whether the 157 non-caQTL calls are small real effects or false positives is not settled here: the 20-donor allelic ratio shows no rank agreement in that panel, Spearman 0.009 (−0.101 to 0.112), while the direction of the largest motif change matches the measured effect at 74.2% of them, and Storey's $\pi_0$ on the non-caQTL P values is 0.70.

### Supplementary Tables

**Supplementary Table 1 | Library design, oligonucleotide sequences and accessibility scores.** Design annotation, the 181-nt insert and 9-nt barcode, the hg38 window and the masked editing score in each treated replicate and each plasmid control, for all 7,499 shipped oligonucleotides.

**Supplementary Table 2 | Sample manifest and sequencing depth.** Reads, oligonucleotides reached, depth and median masked score for each of the four treated replicates and the two unedited plasmid-library controls.

**Supplementary Table 3 | Library design and scores in TeloHAEC endothelial cells.** Design annotation, the 181-nt insert and 9-nt barcode, the number of substitutions and the masked editing score in each treated replicate and the plasmid control, with the HepG2 score of the same insert where one was screened, for all 1,500 oligonucleotides.

**Supplementary Table 4 | Genotype-matched genomic windows and endogenous ATAC-seq.** varACCESS scores and ENCODE HepG2 ATAC-seq insertion counts for the 3,770 genomic windows compared.

**Supplementary Table 5 | Allelic effects of caQTL and non-caQTL variants.** Per-replicate and mean allelic effects with their test, the HepG2 genotype and allele-specific ATAC-seq, the published liver benchmarks, the largest motif change, the converging-evidence tier and rank, and two sequence-model predictions, for all 2,083 scored pairs. The published beta is a between-donor slope, not a fold change.

**Supplementary Table 6 | LDLR promoter variant results.** Allelic effects and tests for the 260 designed LDLR promoter variants, with the published saturation-mutagenesis coefficients, sequence-model predictions and UK Biobank carrier counts.

**Supplementary Table 7 | Lipid-trait GWAS panel results.** Allelic effects and tests for the 1,053 designed variants at 18 lipid-trait GWAS loci, with published caQTL status and the MPRA, base-editing and CRISPRi measurements from the companion screens.
